# Translating Virtual Cells into Drug Discovery: A Regulatory-Program-Based Cell State Language for Target Identification and Intervention Planning

**DOI:** 10.64898/2026.12.02.770721

**Authors:** Liang Liu, Jie Yan, Liming Zhao, Rui Yin, Yanfei Sun, Junyu Wang

**Affiliations:** DeepVita AI, Boston, MA, USA; Key Laboratory of Integrated Chip and Systems, School of Microelectronics, Fudan University, Shanghai, China; National Integrated Circuit Innovation Center, Shanghai, China

**Keywords:** virtual cell, foundation model, tokenization, gene regulatory programme, drug discovery, target identification, mechanism of action, Schrödinger bridge

## Abstract

AI-driven virtual cells promise to accelerate target identification and preclinical validation by forecasting cellular responses to genetic and chemical perturbations in silico. Yet current single-cell foundation models tokenize individual genes or opaque whole-cell embeddings—units that suffer from severe measurement dropout, poor cross-modal transferability and limited mechanistic interpretability in drug discovery workflows. Here we propose a cell state language (CSL) that shifts the basic modelling unit from ∼20,000 noisy genes to a finite, standardized vocabulary of ∼1,000–4,000 co-regulated gene regulatory programmes. Disease states are encoded as sparse programme combinations, and therapeutic interventions act as operators that tilt cellular landscapes towards healthy attractors. In genome-scale K562 Perturb-seq screens, programme-level readouts raise split-half assay reliability from 0.07 for single genes to 0.77–0.87, reconstruct a median 57% of single-perturbation responses through a single dominant axis (versus 30% for principal components) and reduce non-additive noise in double perturbations. We set out eight falsifiable benchmarks, a matched-compute comparison protocol and a 15-month translational roadmap—from open–private lexicons to patient-derived organoid validation —to establish programme-centric virtual cells as a reproducible, interpretable engine for therapeutic discovery.

## Introduction: the translational bottleneck of virtual cells

An AI virtual cell is meant to learn, from population-scale cellular atlases, a generative model that can represent any cell state, predict its response to any perturbation and nominate the interventions that restore homeostasis^1,2^. The industrial promise is straightforward: such models would compress the preclinical funnel, replacing brute-force wet-lab screening with in silico hypothesis generation and combination design. The first generation of single-cell foundation models has pursued this goal with architectures borrowed from natural language processing, and in doing so has adopted an implicit answer to a question that biology has never settled: what is the basic unit of description?

The answers currently on offer differ mainly in granularity. Geneformer orders genes by expression rank^3^; scGPT and scFoundation pair gene identities with binned or continuous values^4,5^; AIDO.Cell and Lingshu-Cell model the full transcriptome as dense or discrete tokens^6,7^; Cell2Sentence and C2S-Scale serialize cells as sentences of gene names^8^; universal and joint-embedding models compress an entire cell into a vector^9,10^. Sequence models such as Evo 2 and ESM3 tokenize nucleotides and residues^11,12^, and perturbation-centred models tokenize experiments as perturbation–readout–context triples^13^. Nearly all of these units are either a single gene, a single nucleotide or an opaque embedding of the whole cell.

The empirical record of this choice is sobering. In zero-shot evaluations, several transcriptomic foundation models performed no better than highly variable gene selection or simple integration baselines^14^; on unseen genetic perturbations, linear predictors matched or exceeded deep models^15^; and the inaugural Virtual Cell Challenge again found competitive statistical baselines^16^. Reported successes are sensitive to metric design^17^: embeddings can emphasize expression patterns shared across conditions at the expense of perturbation-specific changes^18^, and value binning can make a representation fragile to noise^19^. The most informative recent counterexample is CellGemma, which pairs dedicated gene tokens with a training-derived mean-response prior and a residual objective, and reports a mean normalized recovery of 48.9% on Pearson Δ across 32 held-out settings, against 32.7% for a mean-shift baseline^20^. That result sharpens the question rather than settling it: what would a program vocabulary have to add, given the same prior, the same data and the same compute?

Population biology suggests that the answer lies at a coarser scale than the individual transcript. The Chinese Immune Multi-Omics Atlas distils 84,625 regulatory regions and 13,645 target genes into 404 enhancer-driven eRegulons across 73 immune cell types^21^; consensus tumour meta-programmes are routinely summarized by tens of genes^22^; and matrix-factorization studies recover a modest number of recurrent activity programmes from thousands of genes^23^. Gene-level models do recover such modules internally, but imperfectly and only after the fact^24^. The same lesson was anticipated by Schrödinger, whose argument that macroscopic regularity emerges from the averaging of microscopic fluctuations^25,26^ is, in modern terms, a statement about why a statistical unit can be more reliable than its constituents.

Here we argue that the regulatory programme should be the explicit token of a virtual cell, and we develop the consequences for drug discovery. We formalize a cell state language (CSL) in which ∼1,000–4,000 co-regulated programmes form a finite vocabulary, cell states are sparse combinations of active programmes, and interventions are operators that reshape a probabilistic landscape. We show that in genome-scale Perturb-seq data, programme-level readouts are markedly more reproducible than single genes, that measured perturbation effects are sparse in programme space, and that programme representations give a cleaner baseline for combination screening. We then set out eight falsifiable benchmarks, a matched-compute protocol for testing whether programme tokens improve forecasting, and a staged 15-month translational roadmap with explicit go/no-go gates. Throughout, we separate what the data establish from what remains a testable bet: programme-level measurement is demonstrated, whereas prospective prediction is not.

### Why the gene is the wrong token for industrial discovery

A useful token for drug discovery must satisfy four properties. It must belong to a **finite vocabulary**, so that units can be counted, versioned and compared across institutions. It must be **reusable**, so that the same unit recurs across patients, tissues and assays. It must be **conditionally predictable**, so that surrounding measurements constrain its value. And it must be **interpretable**, so that a medicinal chemist or translational biologist can inspect which molecular features drive it. Genes, whole-cell embeddings, sequence tokens and attractor states meet different subsets of these criteria (Table 1). Regulatory programmes occupy an intermediate scale, and their appeal is precisely that two cells can share a recognizable response while differing elsewhere.

**Table 1.** Units of representation in models of cell state and perturbation response.

| **Approach (representative)** | **Basic unit** | **What it offers** | **Limitation as a drug-discovery token** |
|---|---|---|---|
| Sequence tokens (Evo 2, ESM3) | Nucleotide or residue | Discrete; trained on vast sequence corpora | Far from cell state; no tissue context |
| Rank-ordered genes (Geneformer) | Gene ordered by expression | Robust to batch effects | Discards magnitude; ~2×10<sup>4</sup> weak units |
| Gene with value bin (scGPT, scFoundation) | Gene with binned value | Retains intensity | Sparse and noisy; fragile to binning |
| Whole transcriptome (AIDO.Cell, Lingshu-Cell) | All genes, discretized | Complete coverage | Unit is still a single gene |
| Cell as text (Cell2Sentence, C2S-Scale) | Sentence of gene names | Reuses language models | Semantic loss; artificial order |
| Gene-level residuals (CellGemma) | Gene ranked by expression or residual shift | Predicts condition-specific responses | Truncated output limits genome-wide ranking |
| Spatial and image tokens (Nicheformer, Noetik OCTO) | Spatial expression; H&E tiles | Tissue context | No regulatory layer |
| Perturbation triples (LPM, State) | Perturbation, readout and context | Supports intervention modelling | Weak zero-shot transfer to new actions |
| Attractor state machines (Boolean networks) | Fate and transition rules | Dynamic and interpretable | Does not scale to tissue atlases |
| Regulatory programmes (CSL) | Co-regulated programme with cross-modal loadings | Finite, named, noise-averaging and cross-modal | Needs action-aligned training data; context-dependent senses |

Three bottlenecks follow from tokenizing individual genes, and each is felt most acutely where industrial decisions are made.

**Measurement noise.** Most transcripts are captured at fractions of a unique molecular identifier (UMI) per cell, because transcription is bursty^27^ and capture efficiency is low. A typical gene therefore contributes a noisy, often zero, readout, and single-gene statistics inherit that noise. In the K562 control cells analysed below, the median split-half reliability of a single variable gene is 0.07, and fewer than one in three hundred variable genes exceeds 0.8. A readout with this reliability cannot support a dose–response decision, a potency ranking or a target triage.

**Benchmark fragility.** When the unit is a gene, model comparisons are dominated by priors, metrics and data processing rather than by biology^14–17^. The practical consequence for a pharmaceutical team is that a reported gain in predictive accuracy rarely survives a change of cell line, assay platform or metric. A vocabulary that compresses noise at the level of the unit is attractive partly because it makes such comparisons more stable, not only because it may predict better.

**The translational modality gap.** Drug discovery spans single-cell transcriptomics, spatial omics, high-content imaging and routine clinical histopathology. A vocabulary tied strictly to RNA counts cannot natively bridge a preclinical screen and a diagnostic haematoxylin and eosin (H&E) slide. Pathology foundation models can now predict expression programmes from H&E images^28,29^, and spatial models supply tissue context^30,31^, but neither provides a shared, named coordinate system in which a preclinical programme and a clinical programme are the same object.

A fourth consideration is cultural rather than statistical. Phenotypic screening programmes are interpreted through mechanism-of-action (MoA) annotations, and resources such as the Connectivity Map exist precisely to connect compound response profiles with shared activities^32^. A representation whose axes are named, reusable programmes is legible to the teams that must act on it; a 20,000-dimensional gene vector is not.

### A regulatory-programme vocabulary for cell states

#### Words, sentences and verbs

CSL has four descriptive levels and one class of operators.

**Characters: molecular units.** Genes, chromatin peaks, proteins and image features with their measured values. Characters are modality-specific and noisy, and are never modelled one at a time.

**Words: regulatory programmes (the token).** A programme π_k is a set of co-regulated molecular units with cross-modal loadings w_k: a transcription-factor-driven gene module together with the enhancers that control it and, where measured, the proteins and morphological features that report it. We expect K ≈ 1,000–4,000 programmes to cover human tissues, of which a few hundred are tissue- or disease-specific.

**Sentences: cell states.** A cell is a sparse set of active programmes with quantized activity, s = {(π_k, q_k)}, in which only a small fraction of the K programmes is active. Sentences are ordered by activity, which gives a canonical serialization for sequence models, and can be clustered into tens of thousands of recurrent typical states.

**Discourse: tissue organization.** Cells in a section form a spatial graph, and tissue is modelled as a Markov random field over sentences, p({s_i}) ∝ Π_i ψ(s_i) Π_(ij) φ(s_i, s_j), capturing niches and cell–cell communication.

**Verbs: actions.** Targeted genetic perturbations, drugs, cytokines and combinations. Dose and elapsed time describe the exposure; tissue, genotype and baseline niche specify the context. New actions can be described by target or chemical features, which is what allows a lexicon trained on public screens to accept a proprietary compound.

### Design principles from statistical physics

Two arguments motivate the design, and both are quantitative rather than metaphorical. The first concerns noise. For a gene with mean count m and burst size b, the negative-binomial (telegraph-limit) variance is m(1 + b). If a readout aggregates k genes driven by a common regulator, the intrinsic, gene-specific fluctuations add independently while the shared component is the signal, so that

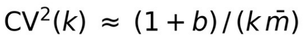

Demanding a coefficient of variation ε gives a minimum readout size k_min ≥ (1 + b)/(m̄·ε²). With burst size 4 and ε = 0.3, a reliable readout requires roughly 11 genes at 5 UMI per gene, 56 genes at 1 UMI and about 280 genes at 0.2 UMI. Simulations confirm the scaling and show that the zero-inflation usually called dropout disappears at the programme level (data not shown). Equation (1) is an approximation with two conditions: the member genes must report a shared quantity, and their gene-specific noise must be well behaved. Both must be checked programme by programme.

The second concerns state and dynamics. A cell type is not a static configuration but a far-from-equilibrium steady state maintained by dissipation^25,33^. Waddington’s landscape gave this a picture^34^; attractor theory gave it mathematics^35–38^; and the landscape can be quantified as a quasi-potential U = −ln P derived from the steady-state probability, with a curl flux that captures the non-equilibrium part^39^. CSL inherits this structure in programme coordinates, where it is low-dimensional enough to be estimated and interpreted. Schrödinger’s bridge problem—the most probable path of a diffusing population between two observed marginals^26,40^—then supplies the transition model, computed in programme space and conditioned on an action.

A crucial distinction must be preserved. Aggregating co-regulated genes improves how well each cell’s state is measured; it does not, by itself, resolve the non-identifiability of dynamics from destructive snapshots^41^. Even perfectly measured cells, in unlimited numbers, are compatible with many dynamics. What adds the missing information is lineage from genuine barcoding, time courses and perturbations. CSL’s claim here is deliberately narrow: once such information exists, a programme-level representation may use it more efficiently. We state this as a testable prediction (H8) rather than as a property of the representation.

### Grammar: three moods of one conditional distribution

For response prediction we define an action-conditioned transition kernel P(s′ | s, u, c, niche). Together with the observation model, it supports three uses of the language, and these map directly onto three decisions that a drug programme must make (Fig. 1).

**Fig. 1.**
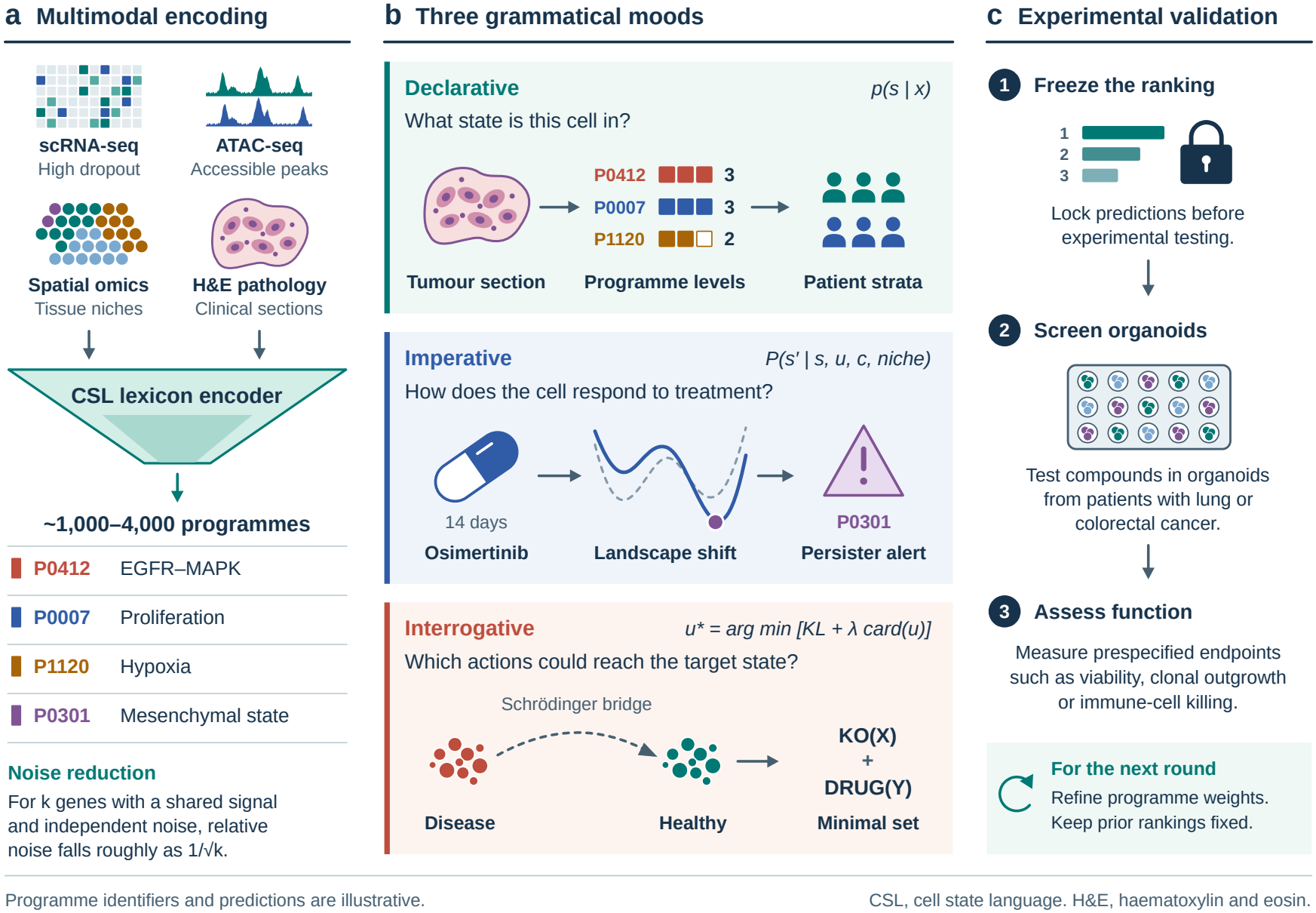
The cell state language engine for drug discovery. a, Multimodal assays—single-cell RNA sequencing with high dropout, ATAC-seq, spatial omics and clinical haematoxylin and eosin (H&E) pathology—are compressed by a lexicon encoder into named regulatory programmes. For k genes reporting a shared signal with independent gene-specific fluctuations, relative noise falls approximately as 1/√k. b, Three grammatical moods of one action-conditioned transition kernel: declarative inference of a state from measurements (patient stratification), imperative prediction of the consequence of an action (drug-tolerant persister alert after osimertinib) and interrogative planning of the minimal intervention that moves a disease state towards a healthy attractor. c, Lab-in-the-loop validation: model rankings are frozen before wet-lab execution, tested in patient-derived organoid (PDO) screens against prespecified functional endpoints, and used to refine programme weights rather than rankings. Programme identifiers are illustrative.

**Declarative: what is this cell?** Inferring a state from measurements, p(s | x), is cell annotation and patient stratification. A tumour biopsy is reduced to a sparse programme sentence—for example [proliferation 3, EGFR–MAPK 3, hypoxia 2]—which can be compared across patients and across assays.

**Imperative: what happens if I act?** Given a lung adenocarcinoma cell reading [proliferation 0.8, EGFR signalling 0.9, hypoxia 0.3], what follows 14 days of osimertinib? An illustrative answer, [proliferation 0.2, EGFR signalling 0.1, mesenchymal 0.6], would flag a drug-tolerant persister state before it is observed clinically.

**Interrogative: which actions reach a target?** Planning asks for the minimal set of actions that moves a disease state towards a healthy attractor:

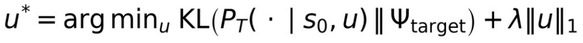

This is target and combination discovery formulated as an optimal-transport query: the model is asked to find the cheapest intervention that closes a distributional gap, with an explicit sparsity penalty so that the answer is a short list a team can test.

### Learning the lexicon

Programme discovery is a mature field—matrix factorization^23^, supervised and knowledge-guided factor models^42,43^, transcription-factor regulons^44^ and enhancer-driven multiomic regulons^45^—and population atlases now apply it at scale^21^. CSL adds five admission criteria, each with an explicit quality check: candidate discovery by sparse dictionary learning on paired RNA and chromatin data, with motifs and pathway databases as soft priors; discretization of activities by vector quantization^46^, monitored for codebook usage and entropy; cross-modal binding, requiring that the same cell or section maps to the same programmes from each modality; stability selection, admitting a programme only if it recurs across batches, centres and donors; and action alignment, selecting dictionaries on training perturbations and measuring sparsity once on held-out perturbations. The resulting objective combines reconstruction, sparsity, masked-programme modelling, action-conditioned bridge prediction and spatial context (Box 1).

#### Box 1 | The CSL formalism (v0.1)

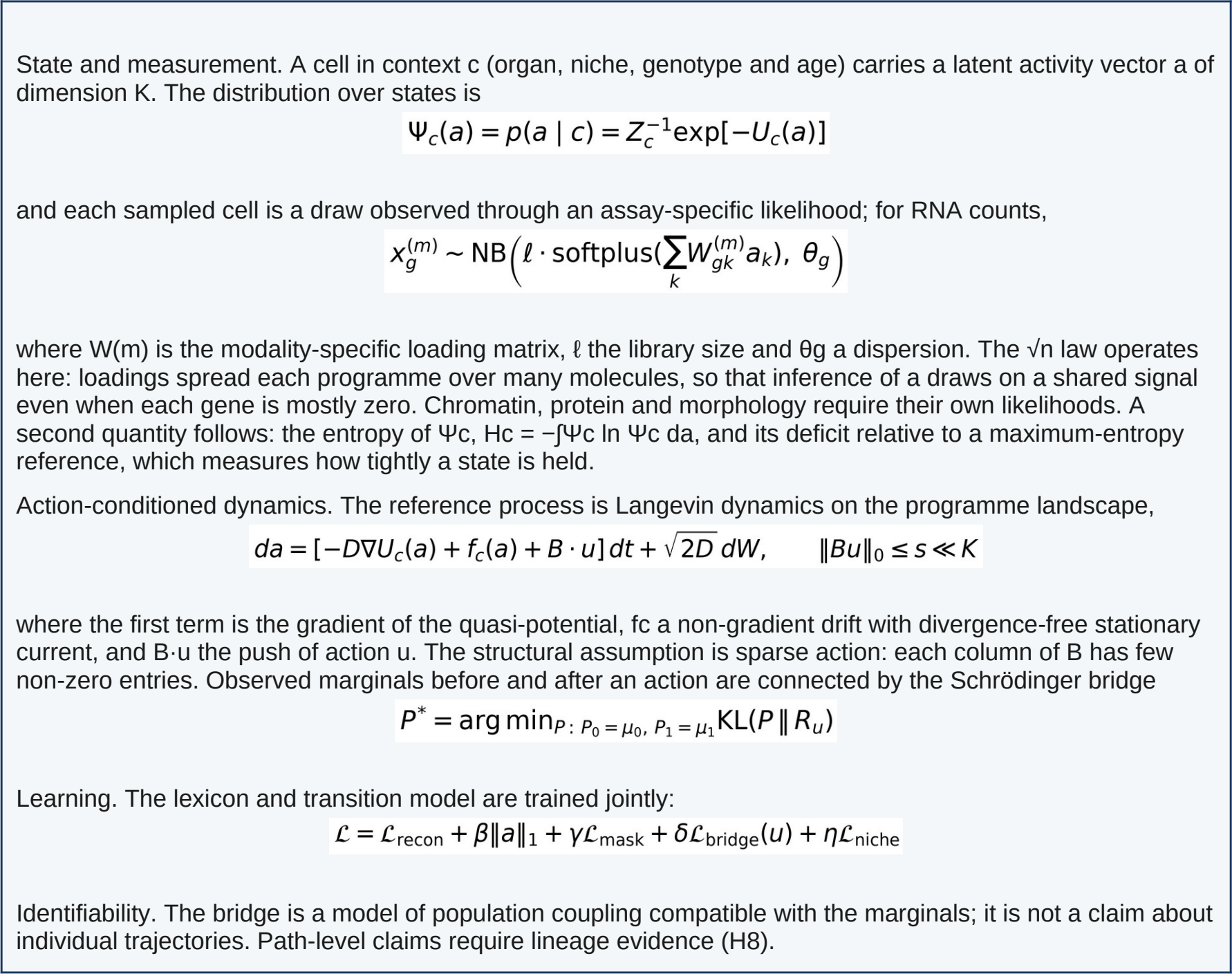

### First evidence from genome-scale Perturb-seq

We tested three predictions in public perturbation data harmonized through scPerturb^47^: a combinatorial CRISPR activation (CRISPRa) screen^48^ and a genome-scale essential-gene CRISPR interference (CRISPRi) screen in K562^49^. We asked whether programme scores are internally consistent in held-out control cells (H1), how compactly a dictionary describes an observed response to a held-out perturbation (H2), and whether pairs of perturbations combine additively (H3). The analyses are deliberately narrow—one cell line, transcriptome-only readouts—and we return to that limitation below.

### Programme readouts are more reliable than genes

In unperturbed K562 cells sequenced to a median of 15,425 UMIs, count splitting for single variable genes^50^ gives a median reliability of 0.07 (interquartile range 0.03–0.13), and only 0.3% of 3,000 variable genes exceed 0.8. Averaging genes from programmes learned on independent cells changes this sharply: reliability rises from 0.08 with two genes to 0.40 with 16, 0.77 with 64 and 0.87 with 128 (Fig. 2a). Expression-matched random genes also gain reliability, because K562 cells share global axes of variation such as growth and the cell cycle, but programme genes are more reliable at every size, and 128 random genes reach only the level of 64 programme genes.

**Fig. 2.**
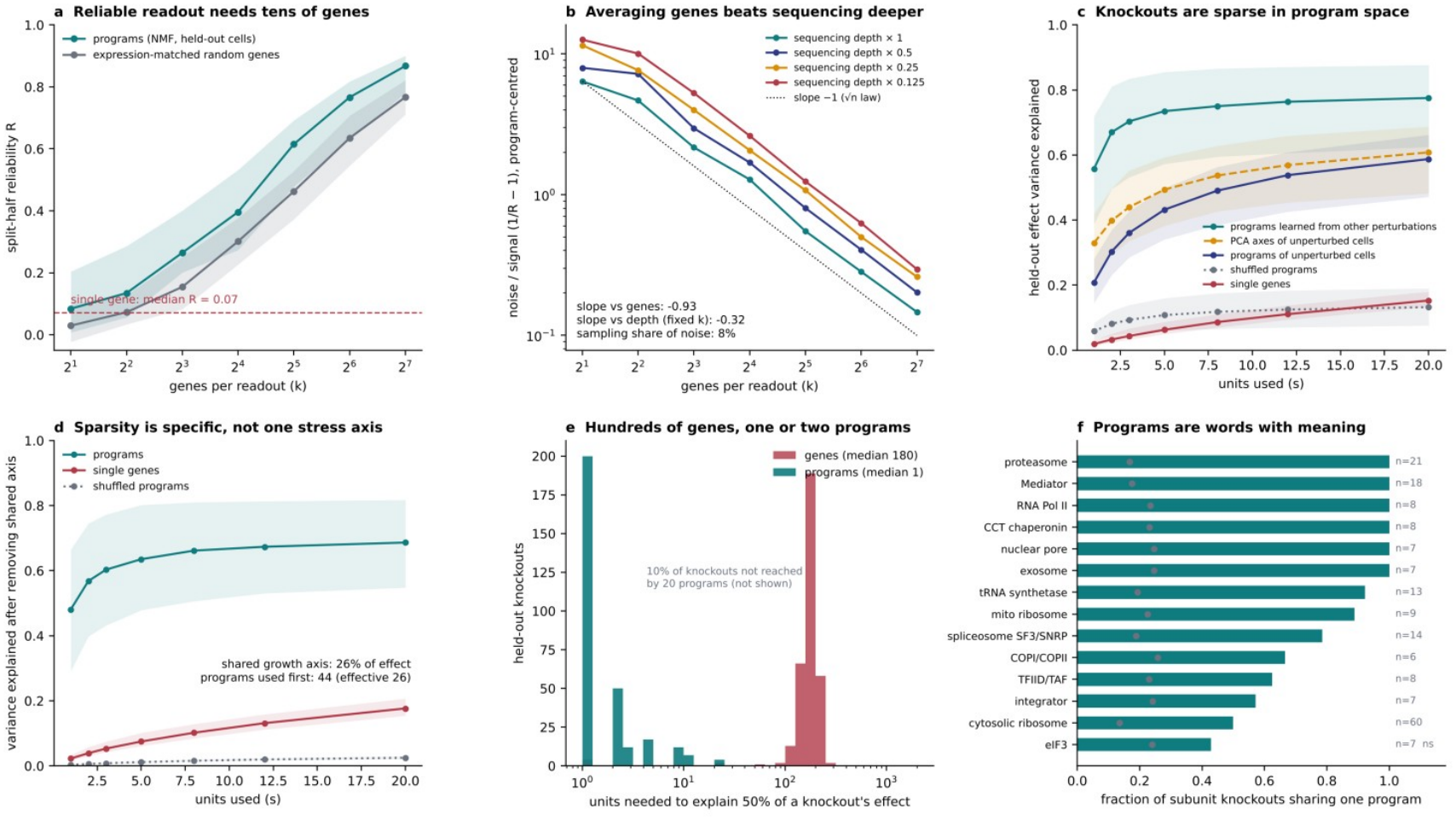
Programme readouts, sparse reconstruction and complex coherence in K562. a, Split-half reliability of readouts averaging k genes drawn from non-negative matrix factorization (NMF) programmes learned on half of 11,855 unperturbed K562 cells and evaluated on the other half (teal), compared with expression-matched random genes (grey) and single genes measured by count splitting (red dashed line). Lines, medians over 20 programmes; bands, interquartile range. b, Noise-to-signal ratio, centred per programme, against k at four sequencing depths obtained by binomial thinning. Noise falls with gene number close to the √n rate but only weakly with depth; a fit of (1/R − 1) = (a/m̄ + c)/k attributes a median 8% of gene-specific noise to sampling. c, Fraction of squared effect magnitude of held-out knockdown effects (337 of 674 essential-gene knockdowns with clear transcriptional phenotypes) explained by s units chosen by orthogonal matching pursuit: programmes learned from the other 337 knockdowns (teal), PCA axes and NMF programmes of unperturbed cells, the same programmes with gene labels shuffled, and single genes. d, As in c after projecting out the shared growth and translation axis and relearning the programmes. e, Units needed to explain half of each held-out knockdown’s effect. f, Fraction of subunit knockdowns of each complex that select the same first programme, against random expectation (grey points); all complexes except eIF3 exceed chance (permutation P < 0.01). Panel labels ‘knockout’ and ‘knockouts’ denote CRISPRi knockdowns.

The scaling follows the predicted law. Within programmes, the noise-to-signal ratio falls with gene number at a log–log slope of −0.93 at full depth and −0.95 to −0.97 at reduced depths (Fig. 2b). Sequencing depth matters far less: at fixed gene number, an eightfold reduction in depth changes the ratio with a slope of only −0.32, and a two-component fit attributes a median 8% (interquartile range 6–11%) of gene-specific noise to sampling. Most gene-specific variation therefore persists across thinning levels; transcriptional bursting and contributions from other programmes are the plausible sources. This is why deeper sequencing is a poor substitute for a better unit: reliability is bought by averaging genes, not by counting more molecules of the same gene.

### Measured perturbation effects are sparse in programme space

Of 2,057 essential-gene knockdowns, 674 changed expression clearly beyond size-matched resamples of control cells. We learned 60 programmes from the effects of a random half and asked how well they describe the other half. One programme explained a median 56% of a held-out knockdown’s effect, two explained 67% and five explained 74% (Fig. 2c), and 83% of held-out knockdowns reached half of their effect with five programmes or fewer. In gene space the same effects are dense: a median of 180 genes is needed to account for half of the effect and 553 for 80% (Fig. 2e). Shuffling gene labels within programmes, which preserves their size and weight distribution but destroys co-regulation, reduced the variance explained by five programmes to 11%.

Two controls address the obvious objection that a generic stress response drives these numbers. First, a shared growth and translation axis does exist (up: TPT1, EEF1A1, EEF1G; down: YBX1, PA2G4, SRM), but it accounts for a median of only 26% of a held-out effect. After projecting it out and relearning the programmes, one programme still explained 48% of the remaining effect and five explained 64%, against 1% for shuffled programmes and 8% for five single genes (Fig. 2d). Held-out knockdowns used 44 different programmes as their first choice (effective number 26), not one. Second, the programmes carry biological meaning: all 21 proteasome subunit knockdowns selected the same programme, as did all 18 Mediator, all 8 RNA polymerase II, all 8 CCT chaperonin, all 7 nuclear pore and all 7 exosome subunits; 12 of 13 tRNA synthetases and 8 of 9 mitochondrial ribosome subunits did so as well, against 14–26% expected by chance (Fig. 2f; permutation P < 0.01 for 13 of 14 complexes).

One result tempers the conclusion. Programmes learned only from unperturbed cells explained less of the knockdown effects than programmes learned from other knockdowns (43% versus 74% with five programmes) and no more than principal components of the same cells (49%). Steady-state variation reveals only part of the lexicon; programmes that are silent in unperturbed cells appear only when they are perturbed. This is why action alignment is part of lexicon learning, and why perturbation data belong to the training corpus rather than only to the benchmark.

Single genes are a weak comparator, so we also tested a linear basis of the same dimension learned from the same data. Across five splits of the 674 perturbations (1,685 repeated evaluations), one programme learned from the training knockdowns explained a median 57% of a held-out knockdown’s effect, against 30% for the best single principal component of the same training effects, 25% for the first principal component and 6% for independent components (Fig. 3a). Programmes outperformed the best s principal components for 96% of held-out knockdowns at s = 1 and 97% at s = 5, and the two converged by s = 20 (76% versus 75%). The dictionary thus provides a compact description of measured responses. We emphasize that the best axes and their coefficients were selected using each observed test response; forecasting that response from controls and the intervention identity alone is a separate task, and is the subject of the benchmark protocol below.

**Fig. 3.**
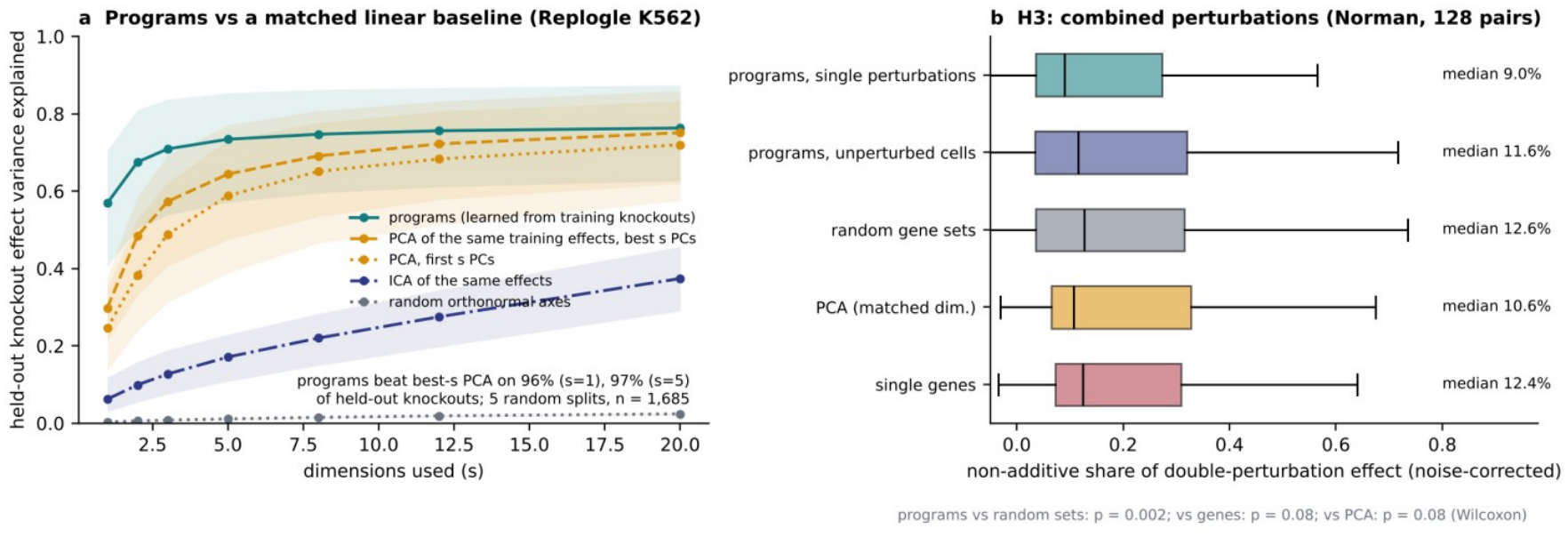
A matched linear baseline and combination additivity. a, Fraction of the squared magnitude of observed held-out CRISPRi effects explained by s dimensions learned from the same training knockdowns: programmes (sparse dictionary with orthogonal matching pursuit), the best s principal components, the first s principal components, independent components and random orthonormal axes. Lines, medians over five random splits (1,685 held-out evaluations); bands, interquartile range. b, Noise-corrected non-additive share of 128 double CRISPRa perturbation effects in five representations, estimated from independent halves of the cells of each condition. Programmes were learned from single perturbations only.

### Combination additivity improves, but modestly

For 128 double CRISPRa perturbations whose single perturbations were also measured^48^, we asked how much of each combined effect is not explained by the sum of the two single effects. Squared residuals were estimated from independent halves of the cells of every condition, which removes the inflation that sampling noise would otherwise cause. Median additive shares ranged from 87.4% to 91.0% across five representations, consistent with the original report that most gene pairs combine near-additively and a minority interact. Programmes learned from single perturbations were more additive than expression-matched random gene sets (median non-additive share 9.0% versus 12.6%; P = 0.002, Wilcoxon signed-rank), showing that co-regulation, not only noise averaging, contributes. Their advantage over single genes (12.4%) and a dimension-matched principal-component basis (10.6%) did not reach significance (P ≈ 0.08 for both).

H3 is therefore only partly supported, and we report it as such. In this dataset most gene pairs already combine near-additively in gene space, which leaves little dynamic range for any representation to exploit. A decisive test requires combinations with strong nonlinear interactions—chemical combinations in particular—rather than a further reanalysis of the same screen.

Taken together, these analyses establish two claims and leave a third open. Programme aggregation demonstrably improves measurement reliability (H1) and yields a compact, biologically coherent description of measured responses (H2). Whether the same vocabulary improves prospective forecasting (the claim that matters commercially) is not established here and is the purpose of the matched-compute protocol we now specify.

### Eight falsifiable benchmarks and how to run them

A framework that cannot fail is not a scientific proposal, so we state the conditions under which CSL should be rejected (Table 2). The eight predictions divide into three groups: measurement (H1), representation (H2–H4), and generalization (H5–H8). The translational stakes differ by group—H1 and H2 are already supported in K562, H4 and H6 determine cross-modal and cross-cohort usability, and H8 determines whether the framework can support longitudinal decisions such as resistance interception—but the logic is the same: each prediction names a comparison and a result that would falsify it.

**Table 2.** Predictions of the cell state language and how each could be falsified.

| **ID** | **Prediction and current status** | **How it is tested** | **Falsified if** |
|---|---|---|---|
| H1 | Programme readouts are reproducible across batches and centres. *Supported in K562 for split-half consistency and depth thinning (Fig. 2a,b).* | Equal-size programme and expression-matched random sets across depths, then across independent batches and centres. | Programme readouts show no reproducibility gain over matched controls across independent batches. |
| H2 | Responses are sparse in programme space. *Supported in K562 CRISPRi for reconstruction of observed effects (Fig. 2c–f and Fig. 3a).* | Genome-scale Perturb-seq and drug atlases: the number of programmes needed to explain most of each effect, compared with principal components of the same data. | Effects are as dense in programme space as in gene space, or no sparser than in a matched linear basis. |
| H3 | Combined responses are more additive in programme space. *Partly supported: P = 0.002 versus random gene sets, P ≈ 0.08 versus genes and principal components (Fig. 3b).* | Combinatorial Perturb-seq and drug combinations: residual of an additive model, programme versus gene space. | Programme-space residuals are consistently as large as, or larger than, those of matched alternatives. |
| H4 | Cross-modal invariance: programmes learned from RNA and ATAC predict protein and histology. *Untested.* | Held-out modality prediction, including H&E → programme activity. | Gene-level models of equal capacity translate as well. |
| H5 | Negentropy: programme-space entropy rises with ageing and dedifferentiation and falls with effective therapy. *Untested.* | Ageing and tumour atlases, including 428 adults aged 20–77 in CIMA; pre- and post-treatment samples. | Programme entropy is uncorrelated with these axes, or no better than gene entropy. |
| H6 | Transfer: a lexicon learned in one organ or population transfers mainly by recombination. *Untested.* | Lung → colorectal; European-ancestry atlases → the Chinese CIMA cohort: new programmes required and held-out error. | Most programmes must be relearned. |
| H7 | Linguistic statistics: programme usage is Zipf-like and lexicon growth follows Heaps' law and saturates. *Untested.* | Rank–frequency of programmes; new programmes versus cells and organs sampled. | The lexicon grows linearly without saturation. |
| H8 | Lineage: with the same model and the same barcoded lineage data, programme tokens predict clonal fate better than gene tokens. *Untested.* | Lineage-barcoded differentiation data; genes versus programmes as tokens in one architecture. | The advantage disappears, or appears only when lineage is inferred from expression. |

The contested claim is predictive. To test it, we propose to cross two choices in four models. The input vocabulary is either genes or learned programmes; the training target is either the measured change from control or the residual after subtracting a training-derived mean shift, added back at inference. All four models share a backbone, training conditions, action descriptors, compute budget and gene-level output head, and any numerical difference in token count or decoder capacity is reported. CellGemma’s ablation shows why the factors must be crossed: giving a feedforward model residual inputs raised its mean raw Pearson Δ from 0.164 to 0.352 across 32 settings^20^. A programme-token gain that disappears once both arms receive the same residual objective would be a gain of prior, not of vocabulary.

The protocol has four further requirements. Programmes, activity bins and priors are fitted on training partitions only. Perturbation identities are harmonized across screens before holding out actions, action–context pairs or donors. On each held-out condition the predictor sees only controls, action metadata and the priors available to its arm, and is compared with a mean-shift baseline, a matched linear model and a residual-aware feedforward model. All arms are scored on identical splits with gene-level Pearson Δ and top-DEG R², with genome-wide PR-AUC reported separately and paired differences resampled over independent perturbations or donors.

We would regard the predictive claim as supported only if programme tokens improve on at least four of the seven tasks in Table 3 under matched compute, with consistent gains over linear and residual-aware baselines on held-out perturbations. This threshold is arbitrary in the way that any pre-registered threshold is arbitrary, but fixing it in advance is what prevents a favourable post hoc metric from being mistaken for a result.

**Table 3.** Proposed tests of the contribution of programme tokens.

| **Task** | **Metric** | **Question for the comparison** |
|---|---|---|
| Response to held-out actions or contexts | Gene-level Pearson Δ, top-DEG R<sup>2</sup> and PR-AUC, by split | Does a programme input improve forecasts under the same residual objective and priors? |
| Foundation-model ablation | Geneformer V2 (316M) downstream tasks; in silico perturbations scored against size-matched random perturbations | Are programme edits more specific on the same intervention targets? |
| Cross-organ transfer (lung → colorectal) | Error on held-out organ | How much reuse is possible with a frozen vocabulary? |
| Cross-modal translation (H&E → expression) | Gene- and programme-level correlation | Does the same named programme transfer between assays and donors? |
| Batch robustness | Cross-centre state consistency | Does averaging improve consistency across independent batches? |
| Interpretability | Reproducibility of programme identity across fits; agreement with independent annotations | Can a reader assign a stable biological meaning to predictive features? |
| Target hit rate | Confirmed functional outcomes among a fixed number of top-ranked actions | Does a frozen, programme-based ranking yield more validated hits than matched baselines? |

### A staged 15-month translational roadmap

Establishing a regulatory-programme lexicon as an industrial standard requires staged, falsifiable milestones that progressively de-risk biological generalization and experimental translation. We propose three phases with explicit gates, each answering a question that a partner would ask before committing resources (Fig. 4).

**Fig. 4.**
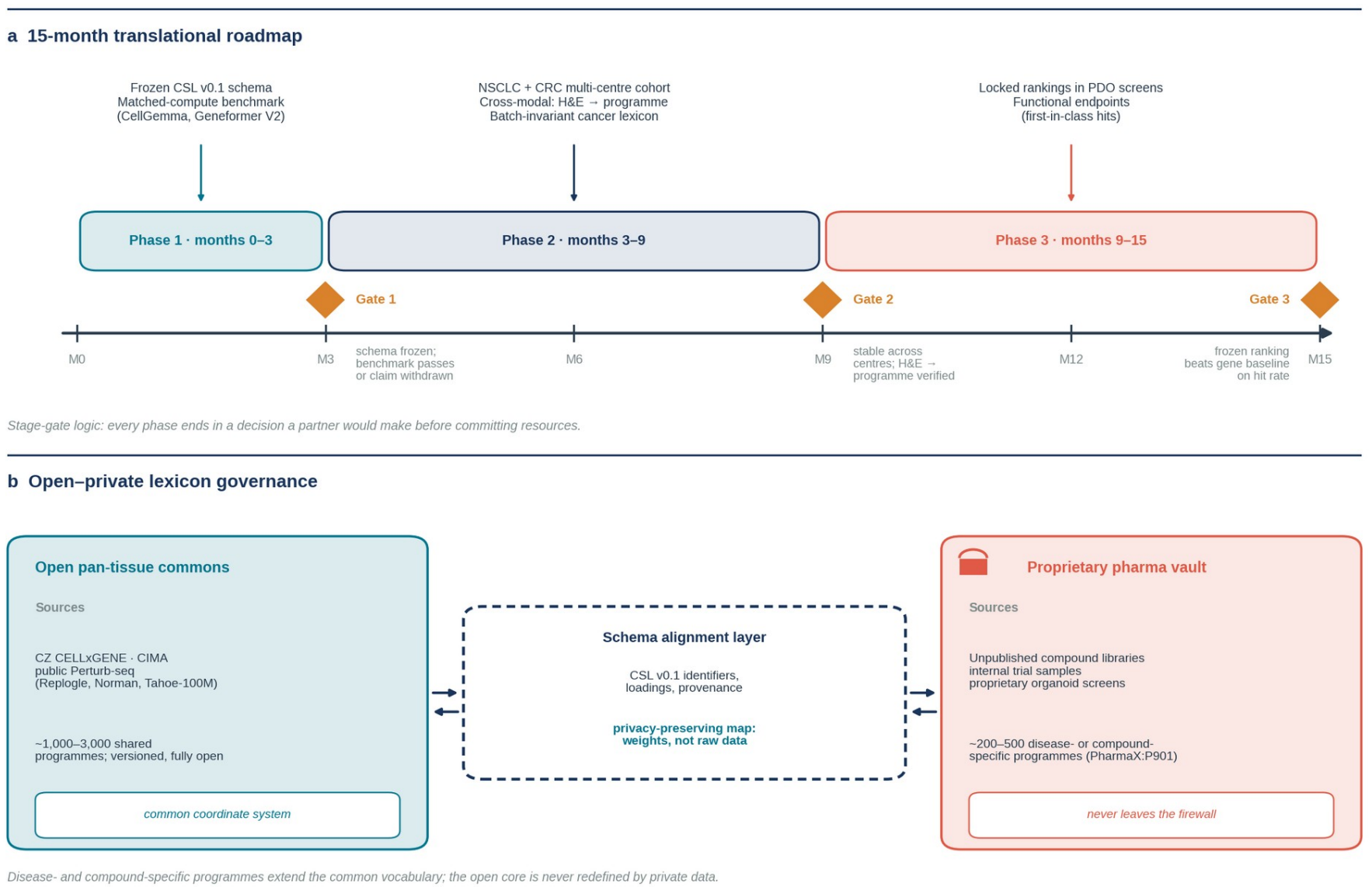
A 15-month translational roadmap and open–private lexicon governance. a, Matched-compute benchmarks, multi-centre lung and colorectal cancer cohorts and prospective organoid tests of frozen rankings. b, Sponsors map private programmes to the open lexicon by sharing programme weights while keeping raw data on site. Box 2 describes the CSL v0.1 specification and proposed checks for batch effects. NSCLC, non-small-cell lung cancer. CRC, colorectal cancer.

**Phase 1 (months 0–3): lexicon standardization and matched-compute benchmarking.** We would formalize the CSL v0.1 open schema—encoding each programme with explicit molecular loadings, transcription-factor drivers, tissue provenance and versioned identifiers—and establish the federated governance model described in Box 2. In this architecture, an open pan-tissue lexicon provides a common coordinate system across institutions, while pharmaceutical partners can map proprietary disease- or compound-specific programmes without exposing raw single-cell data. Concurrently, we would run the four-arm ablation above against gene-level and residual-aware models, including CellGemma and Geneformer V2^51^, across public genome-scale genetic and chemical perturbation atlases^48,49,52^. Following CellGemma’s diversity-scaling results^20^, sampling budgets would prioritize breadth across distinct perturbation mechanisms and cellular contexts over redundant sequencing depth within single conditions. **Gate 1:** the schema is frozen, the benchmark is public and reproducible, and programme tokens either pass the Table 3 threshold or the predictive claim is withdrawn in its current form.

**Phase 2 (months 3–9): multi-centre stability and cross-modal clinical bridging.** Using paired single-cell, spatial and histopathology cohorts in non-small-cell lung cancer (NSCLC) and colorectal cancer (CRC), we would evaluate programme reproducibility across donors, sequencing centres and assay modalities. Both diseases offer well-characterized drug-tolerant persister states, deep clinical atlases and an urgent need for rational combinations. The primary milestone is to verify whether frozen programme tokens learned from multiomic data can be inferred from routine H&E slides—a prerequisite for deploying virtual cells in clinical stratification, and a test that pathology foundation models make newly plausible^28,29^. **Gate 2:** programme identity is stable across centres, and cross-modal inference from histology reaches a prespecified correlation with RNA-derived programme activity.

**Phase 3 (months 9–15): prospective validation in patient-derived organoids.** To move beyond retrospective transcriptomic metrics, frozen CSL models would nominate minimal genetic or small-molecule combinations predicted to revert resistant tumour states towards drug-sensitive attractors, and rankings would be locked before wet-lab execution. Hits would be adjudicated against prespecified functional endpoints—cell viability, clonal outgrowth or immune-cell killing—alongside transcriptional readouts, and reported across tumour models including predicted non-responders. **Gate 3:** a frozen programme-based ranking yields a higher confirmed hit rate than a matched gene-level ranking at equal experimental cost. Verified pan-tissue and oncology lexicons would then be released to support broader organ-level modelling.

Lung and colorectal cancer are deliberate first choices rather than arbitrary ones. Both have deep single-cell and spatial atlases, well-characterized drug-tolerant and resistant states, organoid systems that support perturbation at scale and clear clinical stakes—which is also why industrial virtual-cell programmes have started there^31^.

#### Box 2 | CSL v0.1: an open specification with private extensions

**Lexicon entry.** Identifier (for example CSL:P0412); human-readable name; driver transcription factors; loadings on genes, peaks and proteins; provenance (datasets, recurrence score); tissue scope (pan-tissue, organ-specific or disease-specific); version.

**Cell sentence.** Context header [organ | compartment | niche | donor age] followed by active programmes in descending activity, each with a quantized level 0–3: for example [lung | epithelial tumour | hypoxic core] P0412:3 P0007:3 P1120:2 P0301:1.

**Action record.** Verb with arguments: KO(gene), OE(gene), DRUG(name, dose, time), MUT(gene, variant), CYTO(name, concentration), TIME(Δt).

**Transition record.** Baseline context and action, with the post-action distribution, elapsed time and assay provenance. Individual paths require lineage evidence; a bridge weight records a model-derived coupling and is flagged as such.

**Governance.** Open specification (CC BY 4.0) and pan-tissue lexicon with versioned releases. Disease- or compound-specific programmes may remain private but must map to the open schema through programme weights; raw single-cell data never leave the sponsor. Evaluation splits and benchmark code are public, and no private programme may redefine the open core.

**Avoiding overfitting to batch effects.** Using training data alone, sponsors would adjust for known technical effects and learn private programmes from residuals orthogonal to the loading vectors of active programmes in the frozen open lexicon. They would retain a candidate only if its activity shift relative to matched controls replicated across independent validation batches and agreed in direction between paired RNA and chromatin accessibility assays.

### Implications for drug discovery

Shifting virtual cells from noisy gene counts to explicit regulatory programmes addresses four persistent bottlenecks in preclinical R&D.

**Mechanism-of-action deconvolution and target triage.** In phenotypic and high-throughput Perturb-seq screens, gene-level signatures are often obscured by batch effects and stochastic dropout. Representing perturbations as sparse shifts across named programmes allows medicinal chemists and biologists to group uncharacterized compounds by shared pathway-level MoA—as our complex-level clustering of proteasome and Mediator knockdowns illustrates—and to distinguish on-target efficacy from generalized cellular stress. Coupled to compound–response atlases^32^, a programme vocabulary turns a similarity matrix into a set of statements about mechanism that a project team can argue with.

**Bridging the transcriptomic-to-functional disconnect.** A central failure mode in AI-driven target discovery is nominating perturbations that alter mRNA expression without producing a therapeutic phenotype. In prospective CellGemma benchmarks, nominated compounds successfully upregulated surface GPNMB in thyroid carcinoma lines, yet failed to enhance CAR-T cell killing in the TPC-1 model because of context-specific resistance mechanisms^20^. This is the strongest available argument that transcriptional accuracy is not a sufficient endpoint for a virtual cell^53^. Within CSL, coupling action-conditioned programme transitions to functional phenotypic assays allows teams to map which programme shifts translate into durable functional efficacy and to model non-responder biology explicitly rather than averaging it away.

**Rational design of combination therapies and resistance interception.** Monotherapies frequently fail when tumour cells traverse non-equilibrium trajectories into drug-tolerant persister states, such as the mesenchymal shift that follows EGFR inhibition in lung adenocarcinoma^54,55^. By formulating intervention planning as an interrogative optimal-transport query on a programme landscape, CSL provides a principled way to screen in silico for synthetic-lethal pairs or adjuvant targets that block escape trajectories before resistance emerges clinically. The output is not a prediction to be trusted, but a ranked, mechanistic hypothesis to be tested in a longitudinal organoid assay.

**Preclinical safety window and off-target liability.** Because a finite lexicon of ∼1,000–4,000 programmes spans both diseased tissue and healthy homeostatic compartments, candidate interventions can be evaluated simultaneously across on-target tumour states and off-target normal contexts. Flagging unintended perturbations of essential lineage or metabolic programmes early in silico can help prioritize candidates with wider therapeutic indices before costly in vivo toxicology. The same property supports indication selection: a compound whose programme signature overlaps a healthy tissue’s core modules carries an obvious liability that a gene-level signature would bury.

### Translational caveats and operational boundaries

Deploying CSL in pharmaceutical workflows requires disciplined adherence to four operational boundaries.

**Context-specific pleiotropy.** Master transcription factors frequently regulate distinct target gene sets across tissues. Programme definitions must therefore distinguish universal core modules from tissue- or disease-specific senses through empirical stability selection rather than static pathway annotations. The schema accommodates this by prefixing each sentence with an explicit context header and by admitting organ- or disease-specific programmes alongside pan-tissue ones, but the boundary between a new word and a new sense of an old word will need empirical rules rather than assertion.

**Causal trajectories require experimental lineage constraints.** Program aggregation suppresses measurement noise, but no mathematical representation can overcome the non-identifiability of cellular dynamics from destructive snapshots alone^41^. Accurately predicting fate bifurcations and long-term therapeutic durability will require integrating CSL with time-resolved sampling, clonal barcoding and longitudinal perturbation screens. Predicted escape trajectories should be treated as prioritized hypotheses, not as evidence.

**The evidence base is narrow.** Our analyses use one immortalized cell line, CRISPR interference of essential genes and CRISPR activation of a few hundred genes, with transcriptome-only readouts. H3 reached significance only against random gene sets (P ≈ 0.08 against genes and principal components), and chemical perturbations have not yet been analysed. H1–H3 must be repeated in primary tissue, with chemical perturbations and across modalities before they can be called general. We state this plainly because the framework’s value to industry depends on not repeating the field’s habit of over-generalizing from a single benchmark.

**Empirical discipline over theoretical analogy.** Statistical physics motivates the scale and structure of a cell state language, but industrial adoption must rest strictly on prospective performance. Programme-centric virtual cells should be judged by a single standard: whether a frozen, interpretable vocabulary delivers higher validated hit rates and cleaner translational biomarkers than matched gene-level baselines.

### Outlook

The next two years will decide whether programme-centric virtual cells are a useful industrial instrument or an elegant description. Three developments would settle much of the question. A public, versioned lexicon with a stable schema would let independent groups compare representations on common ground, much as reference genomes once did for sequencing. A matched-compute benchmark that reports programme and gene tokens under identical priors would separate the contribution of the vocabulary from the contribution of training data and architecture. And a prospective organoid study with frozen rankings would test the only claim that ultimately matters to a drug programme: that a model’s top-ranked interventions are more often real.

We expect the answer to be task-dependent. Programme tokens are already the better measurement unit, and we see no principled route by which a 20,000-dimensional noisy readout outperforms a 2,000-dimensional denoised one for stratification, MoA grouping or combination baseline construction. Prediction is harder: the advantage may be confined to regimes where the relevant programme is shared across contexts and the training corpus covers the action class. Mapping that boundary is a more valuable contribution than another architecture, and it is the work we propose.

### Analysis methods

**Data.** Harmonized h5ad files from scPerturb^47^ (Zenodo record 7041849): NormanWeissman2019_filtered (111,445 cells; 11,855 non-targeting controls; raw UMI counts)^48^ and ReplogleWeissman2022_K562_essential (310,385 cells; 8,563 genes; 2,057 perturbations; 10,691 controls; raw UMI counts)^49^. File integrity was checked by MD5 checksum. Matrices were streamed from disk in blocks; no cells were removed beyond the published filters.

**H1.** Control cells were split at random into discovery and test halves. On the discovery half we selected 3,000 variable genes (binned dispersion z-score; mitochondrial and ribosomal protein genes excluded), scaled log1p(counts per 10⁴) by gene standard deviation and fitted non-negative matrix factorization^56^ with 20 components. For each programme the 128 highest-loading genes formed its core. In test cells, a readout of k genes is the mean of per-gene z-scored log1p(CP10k). For each programme and k = 2, …, 128, three random k-subsets of the core were drawn; each subset was split into two halves four times, and the mean correlation r between half-scores was converted to full-length reliability R = 2r/(1 + r)^57^. Expression-matched random sets drew each gene from the same expression-level bin (20 quantile bins). Sequencing depth was reduced by binomial thinning of counts (p = 0.5, 0.25, 0.125). m̄ is the harmonic mean of per-gene mean UMI counts in the readout. Slopes were estimated after centring log(1/R − 1) per programme (and, for the depth slope, per programme and k). The sampling share is (a/m̄) ÷ (a/m̄ + c) from a non-negative least-squares fit of k(1/R − 1) = a/m̄ + c per programme at full depth. Single-gene reliability used count splitting^50^: a binomial(0.5) partition of each observed count into two complementary counts, correlation of log1p-normalized values, Spearman–Brown corrected.

**H2.** For each perturbation we computed the mean log1p(CP10k) over cells for the 2,000 most highly expressed genes (excluding mitochondrial and ribosomal protein genes) and standardized the difference from the control mean by the control standard deviation per gene. A knockdown was retained if its squared effect norm exceeded three times the 99th percentile of the same statistic for size-matched random samples of control cells (674 of 2,057 with ≥25 cells). Retained knockdowns were split at random into training and test halves (337 each). Dictionaries (60 unit-norm atoms): PERT, mini-batch sparse dictionary learning on training effects (α = 0.5); NAT, NMF of 8,000 control cells; PCA, principal axes of the same cells; SHUF, NAT atoms with gene labels permuted. For each test effect, orthogonal matching pursuit^58^ selected s atoms, and we report 1 − ‖residual‖²/‖effect‖². The gene baseline is the fraction of squared effect carried by the s largest genes. For the shared-axis control, the first principal component of training effects was projected out of all effects and PERT was relearned. Complex membership was assigned by gene-symbol pattern (for example PSMA/B/C/D for the proteasome, MED for Mediator); coherence is the share of members whose first-chosen atom equals the complex mode, compared with 2,000 random draws of the same size from all 674 knockdowns.

**Matched linear baseline.** For each of five random splits of the 674 retained knockdowns into halves, we fitted on the training half a 60-atom sparse dictionary (as above), a 60-component PCA, a 60-component ICA and a random orthonormal basis. For each held-out effect we report the fraction of squared effect magnitude reconstructed by s atoms chosen by orthogonal matching pursuit for the dictionary, ICA and random bases, and by both the best s and the first s principal components for PCA; paired comparisons use the same held-out knockdowns.

**H3.** For every double perturbation A+B with at least 60 cells in A+B, A and B (128 pairs), the cells of A+B, A, B and controls were split at random into two halves. In each half we computed effects relative to the control half in five representations: per-gene mean log1p(CP10k) standardized by the control standard deviation (2,000 genes); per-cell log-activity, log1p(CP10k of a gene set), averaged over cells, for 60 programme gene sets (top 50 genes of the positive and negative parts of 30 dictionary atoms learned from the 105 single-perturbation effects only), for 20 NMF programmes of unperturbed cells and for expression-matched random gene sets of the same sizes; and the gene-space effect projected on the top 60 principal components of single-perturbation effects. With r = e(AB) − e(A) − e(B), the non-additive share is (r₁ · r₂) / (e(AB)₁ · e(AB)₂), where subscripts denote the independent halves; because noise in the two halves is independent, numerator and denominator are unbiased for the noise-free squared norms. Representations were compared with paired Wilcoxon signed-rank tests.

## Code availability

Analysis scripts (streaming h5ad reader, H1, H2, specificity, matched-baseline and H3 analyses, and figure generation) will be deposited with the submission. Random seeds are fixed; the full analysis runs in about one hour on a two-core, 7 GB machine.

## Acknowledgements

We thank Allon Klein for comments on separating measurement reliability from dynamic identifiability and for suggesting the matched linear baseline, and Christina Theodoris for guidance on benchmarking against Geneformer. A theory-focused preprint of this work is available on bioRxiv (doi: 10.64898/2026.12.02.770721).

## Author contributions

F.L. conceived the framework and wrote the manuscript. J.Y. contributed suggestions and revisions. L.M.Z. and R.Y. designed the computational framework for biology. All authors approved the final version.

## Use of AI-assisted technologies

We used OpenAI Codex to compare the manuscript with relevant literature and to help revise the text. All authors reviewed the revisions and take full responsibility for the final manuscript.

